# Head-direction cells align with hippocampal sleep replay

**DOI:** 10.64898/2026.11.28.769911

**Authors:** Sandybel Angeles-Duran, Adel Halawa, Henry Denny, Adrien Peyrache

**Author notes:** Corresponding author: Adrien Peyrache. These authors contributed equally to the work (Sandybel Angeles-Duran, Adel Halawa).

## Abstract

Hippocampal replay during sleep is instrumental for memory, but how its intrinsically organized content relates to upstream inputs remains unclear. Using simultaneous thalamic and hippocampal recordings in mice, we show that head-direction cells fire immediately before hippocampal neurons during sleep. After, but not before, an experience, they reactivate with hippocampal neurons and point along the replayed path. Thus, the head-direction system may orient memory replay during sleep.

## Main

The hippocampus is necessary for the formation of episodic memories ^1,2^. By repeating the activity associated with past experiences, it is thought to help the neocortex to gradually integrate new information without affecting existing memories ^3^.

As the animal explores its environment, hippocampal place cells encode its location in space ^4^. Upstream of the hippocampus, in the anterodorsal nucleus of the thalamus (ADN), head-direction (HD) cells signal the direction the animal is facing ^5,6^. Abolishing thalamic HD cells impairs spatial tuning in the medial entorhinal cortex (MEC) ^7^, one of the main inputs to the hippocampus, and impairs the discrimination of similarly oriented environments by place cells ^8^, suggesting a fundamental role in orienting spatial maps in the entorhino-hippocampal network ^9^. Whether this relationship extends to offline brain states remains unknown.

During non-Rapid Eye Movement (NREM) sleep, hippocampal neuronal ensembles replay the patterns formed during previous wake experience ^10^, a process necessary for memory formation ^11^. While the excitability of the hippocampus is controlled by its inputs ^12^, whether the content of hippocampal replay is internally generated in the hippocampus or remains orchestrated by incoming signals remains debated ^13–15^. Neuronal activity in the HD system remains coherent during sleep, pointing to virtual directions ^6,16,17^, consistent with the idea of a rigid attractor network ^18,19^. Here, we asked whether the virtual direction signalled by HD cells during sleep is aligned with the content of hippocampal replay (**Fig. 1A**).

**Figure 1.**
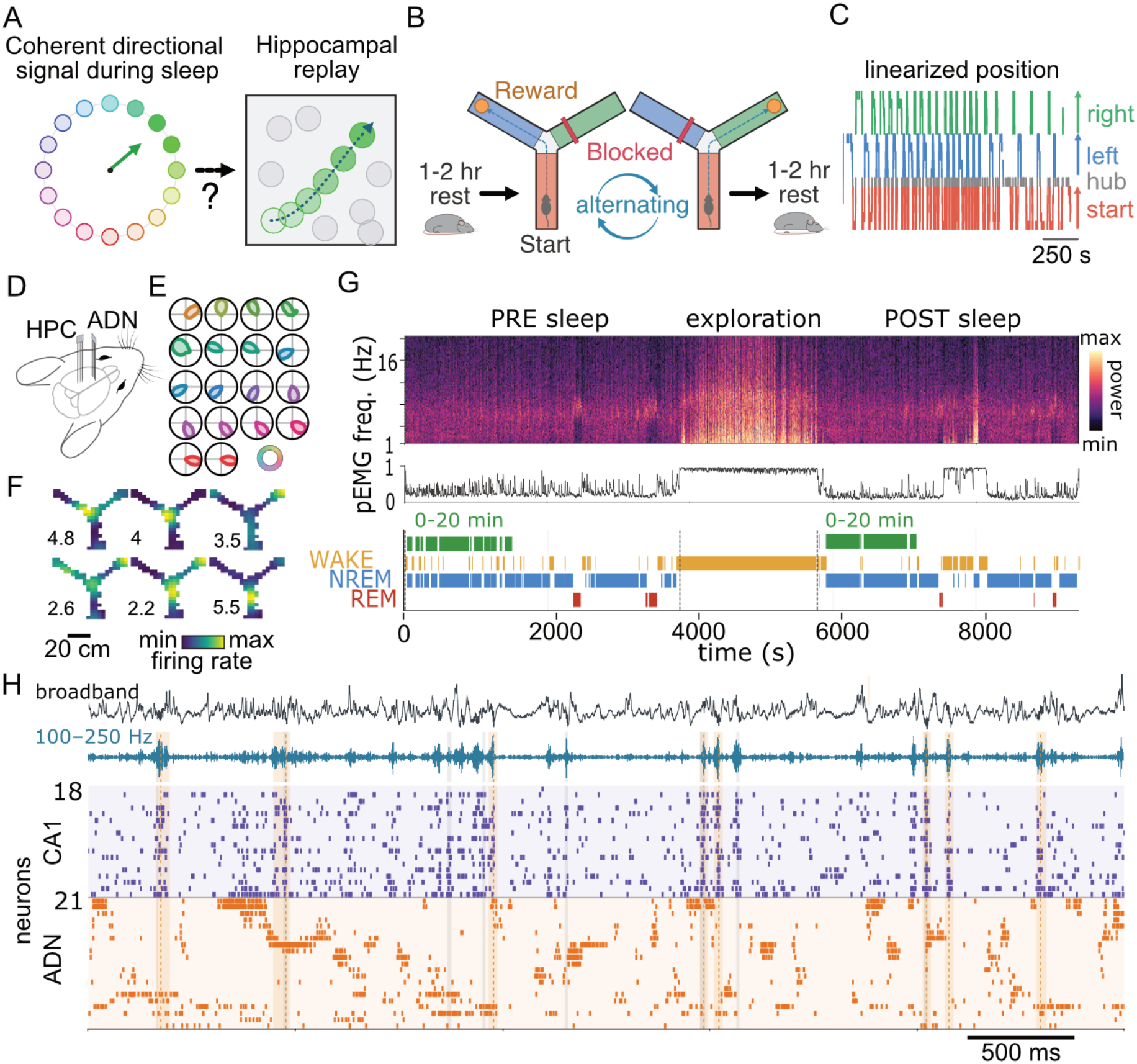
Simultaneous recordings of neuronal ensembles in the hippocampus and the HD system during wakefulness and sleep. (A) The HD system remains internally coherent during sleep, pointing to virtual directions, while hippocampal neurons replay previous experience, yet whether these two phenomena are related remains unknown. (B) Mice performed forced alternations on a Y-maze, and were free to sleep in their homecage for about 1 hour before and after the task. (C) Example linearized trajectory of a mouse during the task. (D) Mice were implanted with two silicon probes targeting the ADN and CA1. (E) Simultaneously recorded ADN-HD cells. (F) Example place fields of CA1 neurons recorded with ADN-HD cells shown in (E). (G) Example hypnogram showing, from top to bottom, the spectrogram of the CA1 LFP, pseudo-EMG (“pEMG”), and state scoring. The first 20 min of NREM sleep are shown in green. (H) Example NREM sleep recording session; from top to bottom: broadband (0-1250 Hz) LFP in CA1; ripple band (100-250 Hz) filtered trace showing intermittent ripples highlighted with orange bands; raster plot of CA1 neurons and ADN-HD neurons. Occurrence of population rate increase in CA1 (“MUA events”) is shown with grey bands. ADN-HD cells were sorted by preferred directions during exploration.

Mice (n=6) were trained on a forced alternation task on a Y-maze (left and right arms being alternately blocked by a door). Each arm was baited and mice ran for about 30 min (range 28-47 min), performing 13.6 +/- 4.5 left/right alternations (mean +/- s.d.; one mouse whose tracking was unreliable is excluded from this count) (**Fig. 1B-C**). We implanted the mice with two silicon probes, targeting the ADN and CA1 region of the hippocampus (**Fig. 1D, Supplementary Fig. 1**), and simultaneously recorded ensembles of neurons during wake and sleep. A majority of ADN neurons were classified as HD cells (**Fig. 1E**) and hippocampal place cells were tuned to the animal’s position (**Fig. 1F**). The task phase was preceded and followed by a sleep session of about 1 hour (**Fig. 1G, Supplementary Fig. 2**). During NREM sleep, CA1 population activity showed intermittent bursts of multi-unit activity (“MUA events”), which tended to co-occur with sharp-wave ripples (SWRs), the hallmark of replay (**Fig. 1H**). Meanwhile, ADN-HD cells, ordered by their preferred direction, displayed the drifting bump of activity characteristic of the sleeping HD system, both between and during the CA1 bursts.

While ADN-HD and CA1 cells showed no fine temporal relationship during wakefulness (**Fig. 2A**, inset), during sleep, CA1 activity was modulated by the fluctuation between DOWN and UP states of ADN neurons (**Supplementary Fig. 3A**) and was additionally preceded (∼50-100 ms) by an increase in ADN-HD cell activity ^20^, which was not qualitatively different between PRE and POST sleep (**Fig. 2A, Supplementary Fig. 3B**). Despite this fluctuation in rate around time of CA1 MUA events, the ADN-HD cell population remained coherent (**Fig. 2B, Supplementary Fig. 3C**). This suggests that ADN-HD excitability consistently co-varies with the excitability of the hippocampus while constantly conveying a well-defined virtual direction signal.

The tight coordination of ADN and CA1 neurons during sleep raises the possibility that it reflects more than an influence on excitability, namely the reinstatement of co-activation formed during wake (reactivation). To test this possibility, we computed the explained variance (EV), a standard measure of reactivation: the variance shared between the wake and POST sleep pairwise spike-train correlations, given the PRE sleep correlations. We compared it to the reverse measure (REV), in which the roles of the two sleep sessions are swapped, so that EV exceeding REV indicates correlation structure that emerged after the experience rather than before it (**Fig. 2C**) ^21^. We selected mice with a sufficient number of cell pairs for reliable comparisons (see Methods). When restricted to times of CA1 MUA events during the first 20 min of NREM sleep (Fig. 2C), ADN-HD cell pairs did not show a stronger similarity between POST sleep and wake than with PRE sleep (n=5 mice, P=0.5, Wilcoxon signed-rank test), consistent with a rigid attractor-like system ^18,19^. As expected, CA1 ensembles showed increased reactivation during POST sleep (n=6 mice, P=0.016). ADN-CA1 pairs showed clear reactivation during POST sleep (n=6 mice, P=0.031). None of the controls (matched number of time bins outside CA1 MUA events) showed a difference in EV and REV (**Fig. 2C**). The reactivation of ADN-CA1 cell pairs held for a large range of analysis parameters (**Supplementary Fig. 4**). Shifting the relative time between ADN and CA1 cell population shows that reactivation tended to be strongest when CA1 activity was correlated with past ADN activity (**Fig. 2D**), especially the first 20 min of NREM sleep, when hippocampal reactivation is the strongest ^21^. Together, these results suggest that experience-specific mapping between a rigid HD attractor-like network and the hippocampal map is reinstated during sleep, opening the possibility that hippocampal replay remains oriented by the HD signal during sleep.

**Figure 2.**
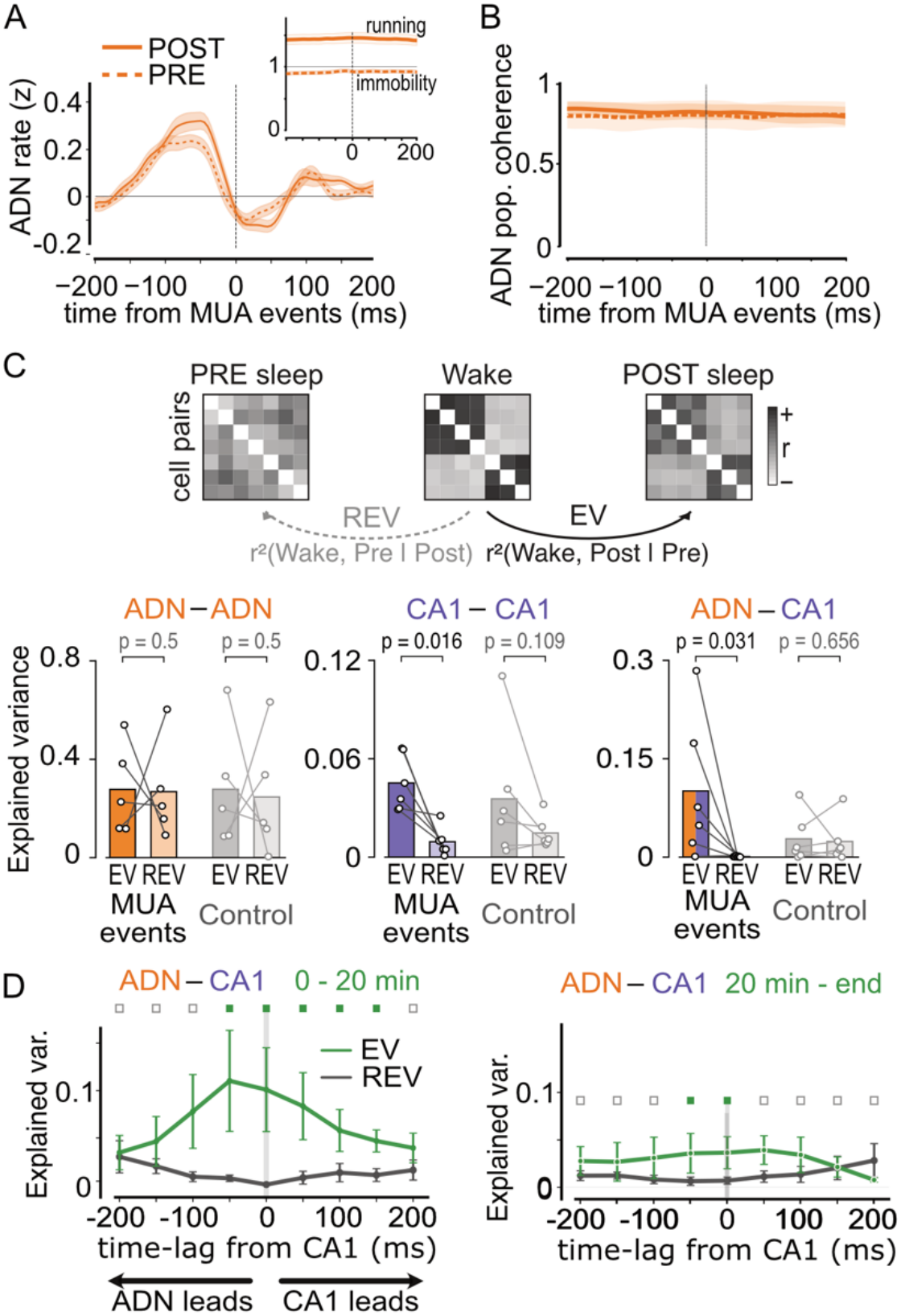
ADN-HD cells lead CA1 activity during sleep and reactivate with CA1 ensembles after experience. (A) Baseline corrected cross-correlograms between CA1 MUA events and ADN-HD neurons during PRE and POST sleeps. Inset shows the average cross-correlation between CA1 and ADN-HD cell spike trains during running and immobility on the maze. (B) ADN-HD cell population coherence around the time of CA1 MUA events during PRE and POST sleeps. (C) Top, reactivation within and between neuronal populations was computed as the explained variance (EV) of firing, that is the conditional neuronal pairwise correlation between sleep POST and wake, given the correlation of sleep PRE, for each animal. EV was compared to reverse EV (REV) where the role of PRE and POST sleeps were swapped. Bottom, EV and REV for ADN-HD cell pairs, CA1 cell pairs, and ADN-CA1 cell pairs at times of CA1 MUA events during the first 20 min of NREM sleep (see Fig. 1G). Control consists in EV and REV during matched number of random times during sleep. (D) Average time-shifted EV and REV of ADN-CA1 neuronal pairs for the first 20 min of NREM sleep (left) and the rest of the NREM sleep session (right) (see Fig. 1G).

On the Y-maze, CA1 and ADN-HD cell ensembles both coded for the visited arms, as each arm was associated with two opposite directions during outbound and inbound runs (**Supplementary Fig. 5**). An example sleep activation pattern shows that when CA1 population activity coded for the right arm, ADN-HD cells stably fired for a direction corresponding to the outbound direction on the same arm (**Fig. 3A**).

To further determine the relationship between the HD signal and hippocampal sleep replay, we selected hippocampal candidate replay events as CA1 MUA events coding one of the three arms with high reliability (see Methods). This analysis was restricted to the four mice with both a reliable head-direction decoder and reliable position tracking (see Methods; **Supplementary Fig. 5**). Across all candidate events, decoded HD was distributed evenly across the six main directions of the task (**Fig. 3B**). Importantly, when replay events were separated across each arm, the decoded direction was clearly bimodal, aligned with the arm’s orientation during POST sleep, but not PRE sleep (**Fig. 3B**). Hence, ADN-HD cells tend to be oriented along the axis of hippocampal replay during POST sleep (**Fig. 3C-D**) (P=1.6 x 10^-13^, binomial test; P<10^-4^, permutation test), a phenomenon that was individually significant in each of the four mice by a binomial test against chance, and in three of the four by a permutation test that does not assume the decoded marginals are uniform (**Supplementary Fig. 6**; see Methods).

**Figure 3.**
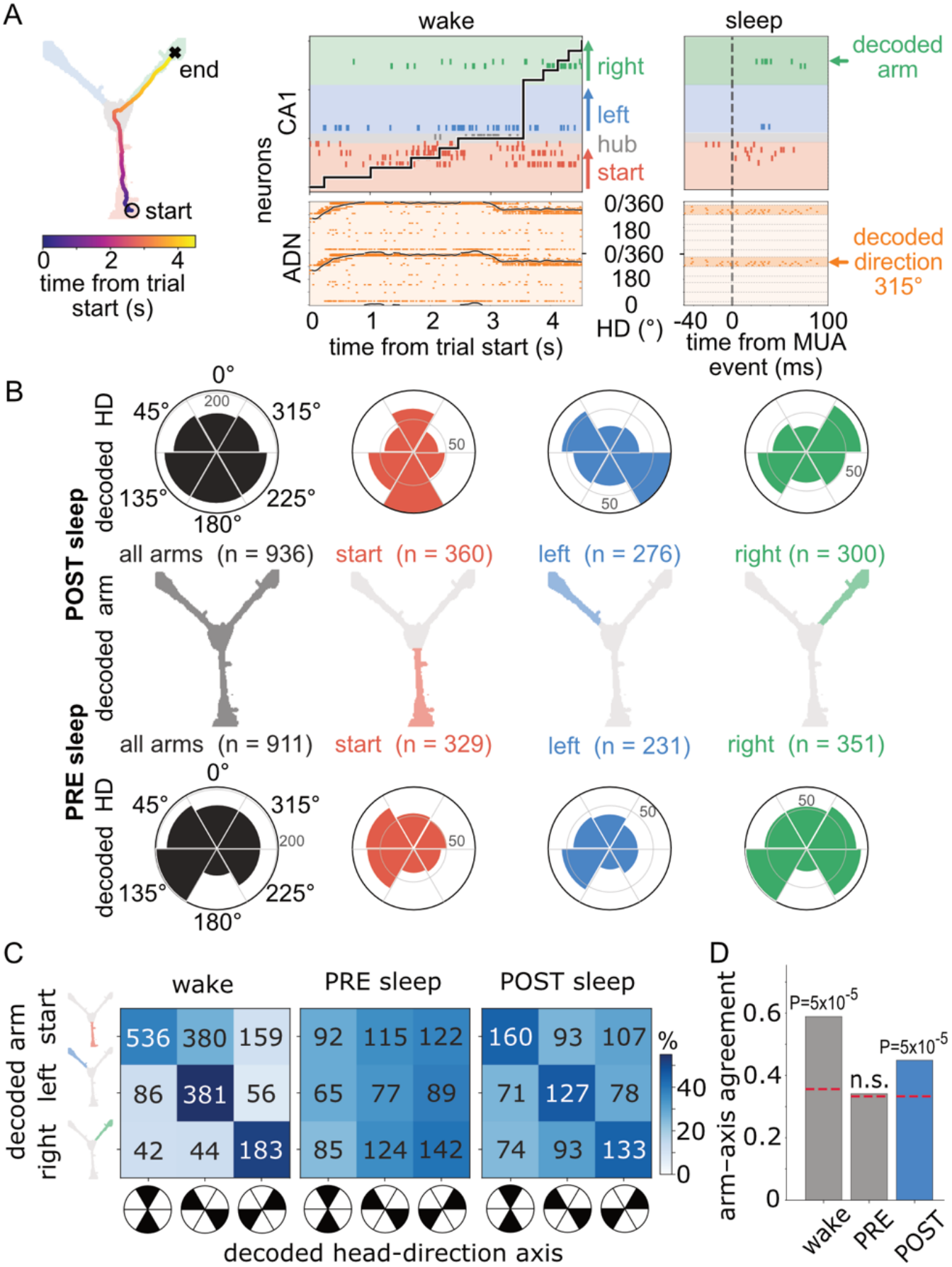
HD cells point along the axis of the replayed arm during POST sleep. (A) Example population activity during a single trial (left) and subsequent sleep (right). Left, example trajectory on a right trial; middle, raster plot of activity in ADN and CA1 during the trial (black line indicates binarized linearized position); right, same as middle but during a candidate replay event. Note the stable firing of ADN-HD cells during the event. (B) Decoded HD during CA1 candidate replay events coding for, from left to right, any arm, start, left, and right. POST and PRE sleep in top and bottom histograms, respectively. Note the bimodal distribution along the orientation of the corresponding arm during POST sleep. (C) Confusion matrix of decoded HD axes and arms during wake (left), PRE sleep (middle) and POST sleep (right). Numbers indicate the number of events in each cell; color codes for the row-wise fraction. (D) Decoded arm-axes agreement for the three epochs, i.e. the proportion of values on the diagonal of matrices in C. p-values reported for the permutation test (see Methods).

Furthermore, the direction of replay (inbound or outbound runs on each arm) was also congruent with the HD signal (**Supplementary Fig. 7**). Like reactivation, congruent replay of hippocampal code for arms and head-direction code for path orientation held across a wide range of detection and smoothing parameters when a single rule was applied to all mice (**Supplementary Fig. 8**). Within individual mice the effect was more parameter-sensitive but largely consistent with the conclusion (**Supplementary Fig. 9**).

Here, we have reported that ADN-HD cells fire immediately before CA1 neurons during NREM sleep (**Fig. 2**). While ADN-HD cells maintained their pairwise coordination during sleep irrespective of past experience, their co-activation with CA1 neurons was experience-dependent, reinstating during POST sleep the patterns formed during the preceding wake episode (**Fig. 2**). Finally, the virtual direction signalled by HD cells during sleep was aligned with the axis of the replayed arm, and only during post-task sleep (**Fig. 3**). While the necessity of ADN-HD cells firing in hippocampal replay is not yet known, these data suggest that the hippocampus remains under the influence of the HD system during sleep.

Our data shows that the coordination of ADN-HD cells is not affected by experience, an observation that supports the attractor-like nature of the HD system ^6,18,19^. The origin of this coherent signal during sleep remains unknown, but recent evidence points to the thalamus as the generator of the HD signal during NREM, while the mammillary body remains the main generator during wakefulness and REM sleep ^22^. The thalamic HD signal then reaches the hippocampus through projections to the post-subiculum and the MEC, where head-direction cells ^6,17,23^ and grid cells ^23,24^ maintain their coordination during NREM sleep.

It remains unknown how the HD signal influences the hippocampus. One possibility is that MEC-HD cells constrain the direction of hippocampal replay directly, through projections to the hippocampus. Another possibility is that the HD signal first influences the direction of grid cell virtual displacement, which in turn would orient hippocampal replay. However, while grid cells in the deep layer of the MEC recapitulate spatial trajectories consistent with their hippocampal inputs ^14^, grid cell ensembles of the superficial layers, the inputs of the hippocampus, are believed to fire independently of hippocampal replay events ^13^. These observations are not necessarily incompatible though, as hippocampal and grid cells may replay incoherent spatial signals that would yet remain similarly oriented.

The hippocampus is certainly not influenced only by the HD system. Other inputs such as auditory cortex signals bias the content of hippocampal replay, suggesting that the hippocampus remains under tight control of a diverse set of inputs during sleep ^15,25^.

To conclude, our findings suggest that the HD system may query the hippocampus with reliable direction signals during sleep, orienting memory replay, as further supported by computational work ^26^. This querying could influence structures beyond the hippocampus, such as the retrosplenial cortex, where HD signals can help stabilize the alignment of high dimensional representations between the hippocampus and its cortical partners during system consolidation ^27^.

## Methods

### Animals

All experiments were approved by the Animal Care Committee of the Montreal Neurological Institute. Adult (>8 weeks old) male C57BL/6J mice were used, obtained from Jackson Laboratories (000664). Animals were given water *ad libitum* and kept under a 12 h light/dark cycle. Animals were food deprived and kept at 85% of their initial body weights.

### Silicon probe implantation

Animals were anesthetized with isoflurane (5% at induction, 1-2% at maintenance, airflow 2 L min-1) and subsequently placed in a stereotaxic frame (Kopf Instruments). Animals were injected subcutaneously with carprofen (20 mg kg-1 body weight) and kept on a heating pad for the entire procedure. Eyes were covered with lubricant eye gel (Systane) before removing fur with Veet hair removal cream. The skin was disinfected with 2% Chlorhexidine before applying 5% lidocaine cream. Surgical instruments were sterilized with a Geminator 500 before opening the skin with a surgical blade. A silver wire was inserted into the cerebellum to serve as a reference and ground. All probes were mounted on a moveable microdrive. Each animal had two silicon probes implanted targeting the ADN and CA1. A combination of 4-shank probes (Neuronexus Buzsaki32, Diagnostic Biochips 64-8) for the ADN and 6 to 8-shank probes (Neuronexus Buzsaki64, Diagnostic Biochips 64-7) were used throughout. A hole was drilled into the skull above the target site large enough to accommodate the size of the probe. Four-shank probes were implanted perpendicular to the midline. Probes were slowly lowered above the target site and secured to the skull using a light-cure adhesive (Kerr OptiBond) and dental acrylic cement (Unifast Trad). A copper mesh was attached with a flowable composite (FusionFlo) around the probe to reduce electrical noise in the recordings. Following the implant, animals were injected subcutaneously with saline (1 mL) and carprofen (20 mg kg-1) and placed on a heating pad until normal behaviour resumed. Carprofen injections were delivered every 24 hours for 72 hours after implantation. All animals were housed individually following the implant surgery and allowed to recover for at least one week before electrophysiological recordings.

Silicon probe implantation coordinates were as follows: ADN implant AP (from Bregma): -0.45, ML (from superior sagittal sinus): -0.75, DV (from dura): 1.5; CA1 implant AP (from Lambda): - 1.8, ML (from superior sagittal sinus): -1.4, DV (from dura): -0.5.

### Recording procedure

Before the surgery, animals were pretrained for at least one week on the choice alternation task on a Y-maze (arm length: 32 cm) made of gray plastic. The environment was surrounded by visual landmarks. Animals were retrained after recovering from surgery. Electrode depth was adjusted during retraining period. Then, animals were recorded during the forced choice alternation. Sleep sessions were performed in the home cage.

Neurophysiological signals were acquired continuously at 20 kHz on a 256-channel RHD USB interface board (Intan Technologies) and captured with Intan RHX software (Intan Technologies). Recording cables were tethered to a motorized electrical rotary joint (AERJ; Doric Lenses). Probes were lowered into the target structure in small (∼35 μm) increments. Data collection began at least 2 hours after the last adjustment.

The animals’ position and orientation were tracked in 3D using several infrared cameras (Flex 13; Optotrack) located above the enclosure and coupled to the Motive motion capture system (Optitrack). Position and head orientation were sampled at 120 Hz and synchronized with the electrophysiological recording via voltage pulses registered by the RHD USB interface board (Intan Technologies). Tracking markers were attached to the headcap. Video recording was captured by an overhead camera (Flex 13; Optitrack) placed close to the rotary joint.

### Tissue processing

Following the termination of experiments, animals were deeply anesthetized using a sodium pentobarbital solution injected intraperitoneally and perfused transcardially with a 0.9% phosphate-buffered saline solution followed by 4% paraformaldehyde. Brains were extracted and stored in 4% paraformaldehyde for 12-24 hours before being transferred to a 30% sucrose solution until the brains sank (48-72 hours). Brains were subsequently frozen to -80 °C and sectioned with a freezing microtome coronally in 40 μm slices. Sections were washed, counterstained with DAPI and mounted on glass slides with ProlongGold fluorescence antifade medium. Sections containing probe tracts were additionally incubated with a Cy3 anti-mouse secondary antibody (1:200 dilution; Cedarlane, 715-165-150) to help visualize the electrode tract. A widefield fluorescence microscope (Leica) was used to obtain images of sections and verify the tracks of the silicon probe shanks.

### Spike sorting and unit classification

Spike sorting was performed semi-automatically using Kilosort 2.5 followed by manual curation using the software Klusters ^28^. At this stage, clusters lacking a distinct waveform and a clear refractory period in their autocorrelogram (0–1 ms bin) were labeled as noise. Cluster pairs showing similar waveforms and a clear refractory dip in their cross-correlograms (0–1 ms bin) were merged.

### Unit selection

A total of 77 ADN and 134 CA1 units were recorded across the six animals. Units with a mean session firing rate below 0.1 Hz were discarded. CA1 units with a mean session firing rate of 5 Hz or above (n = 36) were classified as putative interneurons and excluded; the remaining 98 putative pyramidal cells were further confirmed by burst index greater than 1 and a rate-speed correlation less than 0.3. They were used in all CA1 analyses, including the detection of MUA events. ADN units firing below 0.1 Hz were excluded.

### Behaviour and position linearization

Tracking outliers (samples outside the 1st-99th percentile on any of the three axes, which removes rearing against the wall and periods when the animal was carried) were discarded. Running epochs were defined as all periods in which the animal’s speed did not remain below 10 cm/s for 2 s or more; tuning curves, decoder training and all wake correlations use running epochs only. Position was assigned to one of the three arms or to the central hub by fixed thresholds on each animal’s normalized 500-pixel grid (arm 0, x < 250; arm 1, x > 325 and y > 290; arm 2, x > 325 and y < 210; hub otherwise), and the hub-to-tip axis of each arm was divided into five equal bins, giving 16 ordered linear positions. One trial of the forced-alternation task was the arm sequence start - right - start - left - start; an arm visit was counted when the animal reached the distal 40% of an arm and remained there for at least 0.2 s. Head direction was rotated into the maze frame by a per-animal offset obtained by minimizing the circular distance between head direction and direction of travel during running.

### Sleep state classification

Sleep states were scored with the SleepScoreMaster routine ^29^ of the buzcode toolbox (https://github.com/buzsakilab/buzcode), applied to the hippocampal and thalamic LFP. Wideband signals were downsampled to 1,250 Hz and, for scoring, to 250 Hz. As no EMG was recorded, a pseudo-EMG (pEMG) was derived from the LFP ^30^: the most superficial channel of each shank was band-pass filtered (300-600 Hz) and the mean pairwise correlation between channels computed in 1 s windows every 0.5 s. For each animal, a slow-wave channel (the channel whose slow-wave metric was most bimodal, by Hartigan’s dip statistic) and a theta channel (the channel with the largest share of its 1/f-corrected 2-20 Hz spectrum in the 5-10 Hz band) were selected. Three metrics were then computed on 2 s windows every 1 s, smoothed with a 15 s moving average and normalized to the range 0-1: a broadband slow-wave metric (the negative slope of the 4-90 Hz power spectrum, estimated with IRASA), a theta metric (the largest IRASA-corrected power between 5 and 10 Hz on the theta channel), and the pEMG. Each metric was thresholded at the minimum of its histogram between the two largest peaks (12-25 bins), the theta threshold being set on immobility periods only. NREM sleep was defined as slow-wave metric above threshold; REM sleep as not NREM with low pEMG and high theta; wake as everything else. Bouts of 6 s or less were reassigned (brief NREM or REM to wake; brief wake to REM when adjacent to REM, otherwise to NREM).

### HD and place cell detection

HD tuning curves were computed by dividing the spike count histogram by the occupancy time histogram, using 60 bins of 6 degrees spanning 0-360 degrees, and smoothing the result circularly with a Gaussian kernel with a standard deviation of 3 bins (18 degrees) for display; HD information was computed from the unsmoothed curves as:

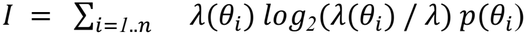

where λ(i) denotes the firing rate of the cell in the i-th angular bin, λ is the cell’s overall average firing rate during exploration, and p(i) represents the occupancy probability—that is, the normalized time spent facing direction i. The resulting information rate (in bits per second) was then divided by the cell’s mean firing rate to yield the information content (in bits per spike), providing a measure independent of firing rate.

ADN cells with HD information above 0.2 bits per spike were classified as HD cells. ADN cells were ordered by the peak of their HD tuning curve in all raster plots.

### Place cell detection

CA1 rate maps were computed from running epochs on a 20 x 20 bin grid covering the maze (2.7 x 3.4 cm bins) and smoothed with a two-dimensional Gaussian kernel (standard deviation of 2.5 bins); cells whose smoothed peak rate exceeded 2 Hz were considered putative place cells. For raster plots, one-dimensional tuning curves over the 16 linearized positions were smoothed with a 1.5-bin Gaussian and cells were ordered by their peak bin.

### Detection of MUA events and ADN UP and DOWN states

MUA events were detected from the putative pyramidal CA1 population within scored NREM sleep. Spikes were counted in 10 ms bins, smoothed with a Gaussian of 1 bin standard deviation and summed across units; contiguous bins above the 98th percentile of the resulting population rate formed candidate events. Events less than 200 ms apart were merged and events longer than 300 ms were discarded. Detection was carried out separately within the NREM sleep of each sleep session, so that the percentile is that of the session analyzed and no event spans a gap in the state scoring.

ADN UP and DOWN states were defined from the ADN population rate (all ADN units) during NREM sleep, binned at 10 ms and smoothed with a Gaussian of 20 ms standard deviation. Bins at or below the 20th percentile of the smoothed rate were candidate DOWN states and were kept when they lasted between 30 and 500 ms. UP states were the intervals between consecutive DOWN states within a single NREM bout, so that no UP state bridges an intervening wake or REM period.

### Cross-correlograms and ADN population coherence

Spike- and event-triggered correlograms were computed over +/-500 ms and displayed over +/- 200 ms, so that no displayed edge is a smoothing artefact. Mean traces use 5 ms bins smoothed with a 10 ms Gaussian for each neuron before averaging across neurons. ADN UP and DOWN states co-modulate the two structures on a timescale of tens to hundreds of milliseconds, and CA1 population events are not uniformly distributed with respect to that cycle; each correlogram was therefore expressed as a deviation from its own slow rate rather than from a flat baseline. The observed correlogram was smoothed with a Gaussian of 150 ms standard deviation to give an expected rate, and the baseline-corrected value is (observed -expected) / sqrt(expected), assuming Poisson statistics ^20^. In wake (Fig. 2A, inset), where there is no UP/DOWN co-modulation to remove and the 150 ms subtraction would also remove genuine slow modulation, each correlogram was instead divided by that unit’s mean rate, so that 1 indicates no modulation; each animal’s reference epoch was capped at its first 1,000 s so that no single animal dominated the pooled immobility condition. For CA1-spike-triggered correlograms, all spikes of an animal’s putative pyramidal CA1 units were merged into one reference train (**Supplementary Fig. 3B**); for event-triggered correlograms (**Fig. 2A**) the reference was the midpoint of each MUA event.

ADN population coherence (Fig. 2B) measures how closely the pairwise correlation structure of the ADN population at a given latency from a MUA event resembles its structure during wake. The wake template is the Pearson correlation of every pair of ADN units during wake running (50 ms bins smoothed with a 1-bin Gaussian). Firing near MUA events was binned at 10 ms and smoothed with a 3-bin Gaussian; for each 10 ms lag from the event midpoint, the ADN population vector at that lag was taken for every event, the Pearson correlation of every pair of units was computed across events, and coherence at that lag is the Pearson correlation between those values and the wake template. Bins falling outside NREM sleep, and pairs containing a unit silent in every event used, were excluded at that lag.

### Reactivation

Spikes of the selected ADN and CA1 units were counted in 50 ms bins, divided by the bin width and smoothed with a Gaussian of 50 ms s.d. Wake bins were then restricted to the running epoch of the wake session. Sleep bins were binned and smoothed over the whole sleep epoch and then restricted to those whose centre fell inside a MUA event, so that an event shorter than 50 ms contributes at most one bin. MUA events were detected for all of PRE or POST sleep before splitting sleep into the first 20 minutes and after 20 minutes; this ensured the calculation of the 98^th^ percentile of population activity was not biased by stage of NREM sleep. For wake, PRE sleep and POST sleep, the Pearson correlation of the rate vectors was computed for every pair of units: ADN-CA1 pairs are the ADN x CA1 block of the matrix, ADN-ADN and CA1-CA1 pairs the strict upper triangle of the corresponding within-region block. Pairs with an undefined correlation (a unit silent in one epoch) were dropped. For each animal, explained variance (EV) is the squared partial correlation between the wake and POST sleep pair correlations given those of PRE sleep, and reverse explained variance (REV) the same quantity with PRE and POST exchanged.

As a control, the whole computation was repeated with the MUA events replaced by randomly placed windows within the same NREM sleep, matched in number and in individual duration and overlapping neither the real events nor one another; nothing else was changed.

For the time-lagged analysis (**Fig. 2D**), the continuous ADN rate trace of the whole sleep epoch was shifted relative to CA1 by -200 to +200 ms in 50 ms steps, after binning but before smoothing and before the restriction to events, so that a shifted bin takes its value from the adjacent recording and never from a different event. The ends of the sleep epoch were zero-padded. CA1 activity was always read inside the detected event and not shifted; wake activity was also not shifted; negative lags correspond to ADN activity preceding CA1 activity.

### Decoding

Three multinomial logistic-regression decoders were trained per animal on standardized population rates in 50 ms bins taken from the running epoch of the wake session: arm (CA1 rates to one of the three arms), head direction from ADN and head direction from CA1 (each to one of six directions). Rates were smoothed with a Gaussian of 1-3 bins, set per animal (see Animal exclusions and parameter selection). Head-direction labels were the circular mean of the tracked head direction within each bin, rotated into the maze frame and assigned to six classes centred on 0, 45, 135, 180, 225 and 315 degrees, with boundaries midway between neighbouring centres. The maze axis of a class is the class modulo 3 (axis 0 = {0, 180}, axis 1 = {45, 225}, axis 2 = {135, 315} degrees), axis k being the orientation of arm k, which has an orientation rather than a direction because the animal runs both up and down it. Hub bins carry no arm and were excluded from the arm decoder but kept for the head-direction decoders. Bins were split once, 80/20 and stratified on axis, with the same split shared by the three decoders so that a held-out bin is unseen by all of them; each training set was balanced by subsampling every class to the rarest, and standardization was fitted on the training bins only.

Sleep MUA events were decoded one at a time, from the mean of the rate vectors of the 50 ms bins whose centre fell inside the event, so that the event rather than the bin is the unit of evidence; events containing no bin centre were not decoded. A wake-trained decoder applied to population bursts carries a systematic class bias, so within each animal and sleep session each class probability was divided by that class’s mean probability over all decoded events of that session and the result renormalized, which is equivalent to imposing a uniform prior. No such correction was applied to held-out wake. The decoded class is the most probable one and its probability is the decoding confidence.

For the event-triggered decoding of Supplementary Fig. 3C, a separate ADN decoder was trained per animal on 10 ms bins smoothed with a Gaussian of 3 bins (30 ms s.d.), using the same six classes. It was first validated by training on the first 80% of running time and testing on the last 20% (the split is in time because neighbouring 10 ms bins share most of their spikes under a 30 ms smoothing kernel) and then refitted on all running bins. Every 10 ms bin of each sleep session was decoded and its maximum posterior probability averaged across events at each 10 ms lag from the MUA event midpoint.

Furthermore, for the example events (as in **Supplementary Fig. 7A**), an ADN decoder (the same six head-direction classes) and a separate CA1 decoder (ten position classes: three equal segments per arm plus the hub) were trained on 10 ms bins smoothed with a Gaussian of 3 bins (30 ms s.d.), using a random 80% of running bins stratified by axis, with classes balanced by subsampling. Each 10 ms bin within the event was decoded independently.

### Candidate replay events and alignment with the HD signal

A MUA event entered the arm x axis analysis when both its decoded arm confidence and its decoded ADN head-direction confidence exceeded that animal’s thresholds, and the direction congruence analysis when both head-direction confidences did. Events were pooled across animals and cross-tabulated as decoded arm against decoded head-direction axis, and the table was row-normalized. Agreement is defined as the fraction of events on the diagonal, with the event rather than the animal as the unit of analysis; the decoded-axis marginal was additionally tested against a flat distribution with a chi-square test. Held-out wake bins, decoded with the same decoders and thresholds but without bias correction, are the positive control, and PRE sleep, which precedes the experience, the negative control.

Congruence between CA1-decoded and ADN-decoded head direction (**Supplementary Fig. 7**) was tested against a within-animal permutation null in which each animal’s CA1 labels were shuffled against its own ADN labels, preserving each region’s distribution of decodes and each animal’s event count and destroying only the pairing (50,000 permutations, P = (hits + 1)/(n + 1)). A flat 1/6 null would be inappropriate because neither decoder’s output is uniform.

### Animal exclusions and parameter selection

Reactivation analyses use all six animals, except for ADN-ADN pairs: one mouse (A2913) had too few ADN-HD cells (2 cells) to compute a reliable EV, leaving n = 5. Decoding analyses (Fig. 3 and Supplementary Figs 5-9) use four animals: A2930 was excluded because its tracking was unreliable and every decoder is trained and scored against tracking, and A2913 because its ADN HD decoder was at chance (macro F1 0.11, chance 0.17). The same four animals are used for the held-out wake control. Decoder confusion matrices (Supplementary Fig. 5) show the same four animals.

The wake smoothing kernel (1-3 bins), the train/test split seed and the three confidence thresholds (arm, 0.5-0.9; ADN head direction, 0.3-0.8; CA1 head direction, 0.2) were set per animal by a grid search (three smoothing widths, four train/test split seeds, seven arm thresholds and head-direction thresholds for each animal), whose criterion was applied to the pooled result and not to individual animals: reactivation significant on the real events and not on the duration-matched control, a significant pooled arm x axis diagonal in POST sleep with no corresponding effect in PRE sleep (P > 0.2), a uniform decoded-axis marginal, and significant CA1-ADN direction congruence. These values are therefore fitted rather than independently estimated. The significance of the pooled result does not depend on them, though its magnitude does. Applying instead a single setting common to every animal (wake smoothing 1 bin, 98th percentile, arm confidence 0.9, ADN head-direction confidence 0.4, CA1 head-direction confidence 0.2, split seed 0) gives a pooled POST sleep diagonal of 0.404, and the same criterion is met in 29 of the 35 cells of the wake smoothing x percentile grid and in all 182 cells of the confidence grid (Supplementary Fig. 8); the equivalent grids for the reactivation analysis are in Supplementary Fig. 4. Supplementary Fig. 9 shows the same two decoding grids computed within each animal separately, at that animal’s own remaining settings; there the criterion is met in 5 to 26 of the 35 cells and in 53 to 167 of the 182 cells depending on the animal, and for one animal (A2925) it is not met at the setting used here.

### Statistics and data analysis

EV and REV were compared across animals with one-sided Wilcoxon signed-rank tests (EV > REV); with six animals the smallest attainable P value is 1/64 = 0.016. For ADN-ADN, n=5 mice, so the smallest attainable one-sided P is 1/32 = 0.031.

Agreement between decoded arm and decoded head-direction axis was tested in two ways: a one-sided binomial test against a 1/3 null, and a permutation test in which the decoded axis labels were shuffled across events, which holds both observed marginals fixed and therefore tests association rather than a busy diagonal. Permutation tests used 20,000 shuffles for the arm × axis tables (Fig. 3, Supplementary Fig. 6) and 50,000 for direction congruence (Supplementary Fig. 7); in the parameter sweeps (Supplementary Figs 8 and 9), each cell was tested with 10,000 shuffles for arm × axis agreement and 5,000 for congruence. The decoded-axis marginal was tested against a flat distribution with a chi-square test. Confidence thresholds and wake smoothing were set per mouse under a criterion that included the arm x axis and congruence tests themselves. The P values reported in Fig. 3D describe the chosen setting and are not corrected for that selection. Supplementary Fig. 8 shows the parameter sweep with a single rule applied to every animal. Supplementary Fig. 9 shows the parameter sweep for each animal.

Analyses were carried out in Python using pynapple, NumPy, SciPy and scikit-learn packages.

### Data and code availability

The recordings and all analysis code will be made available.

## Author contribution

Conceptualization: SAD, AP; Methodology: SAD, AH, HD, AP; Software: AH, HD, AP; Validation: AH, AP; Formal analysis: AH; Investigation: SAD, AH; Resources: AP; Data Curation: SAD, AH, HD; Writing - Original Draft: AH, AP; Writing - Review & Editing: AH, AP; Visualization: AH, AP; Supervision: AP; Project administration: AP; Funding acquisition: AP

## Acknowledgments

We would like to thank Lynda Mainville for technical support. We are thankful to the members of Peyrache laboratory for help and comments all through the project. This work was supported by a Canadian Research Chair in Systems Neuroscience (AP), CIHR Project Grants 155957, 180330, and 190289 (AP), NSERC Discovery Grants RGPIN-2018-04600 and RGPIN-2025-06801 (AP).

