## Supplementary Information for "Head-direction cells align with hippocampal sleep replay"

Supplementary figures 1-9

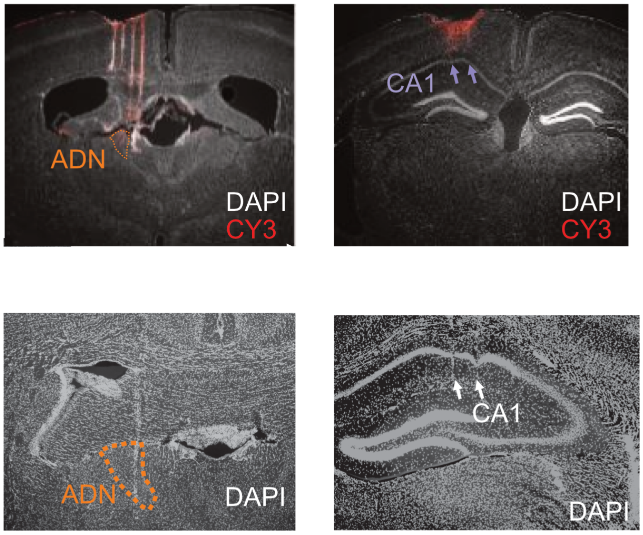


**Supplementary Figure 1** | Representative histology slices from two animals (top and bottom row), showing probe tracks in the ADN and CA1.

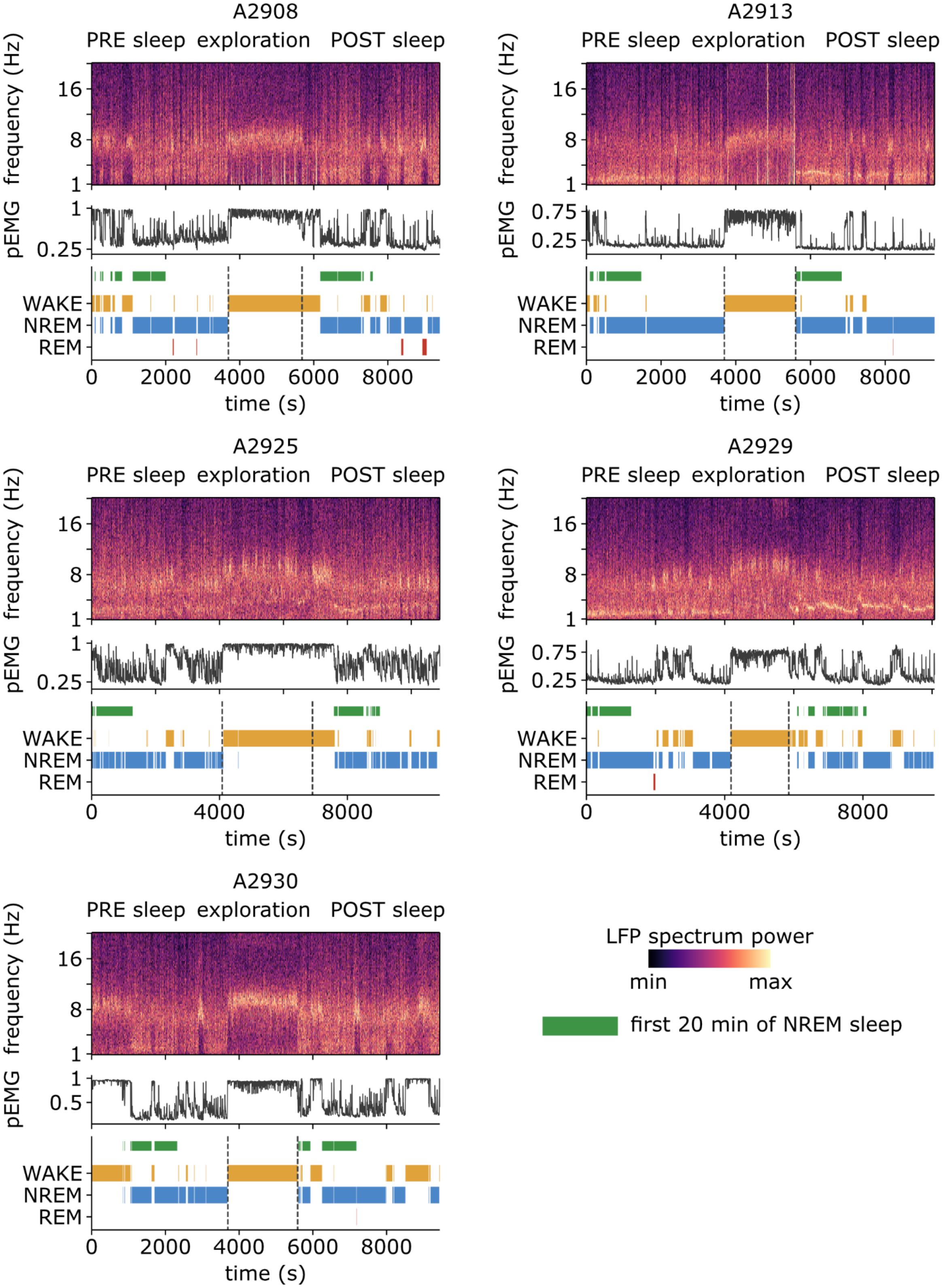


**Supplementary Figure 2 | Hypnograms of the 5 other recording sessions, as in Figure 1.**

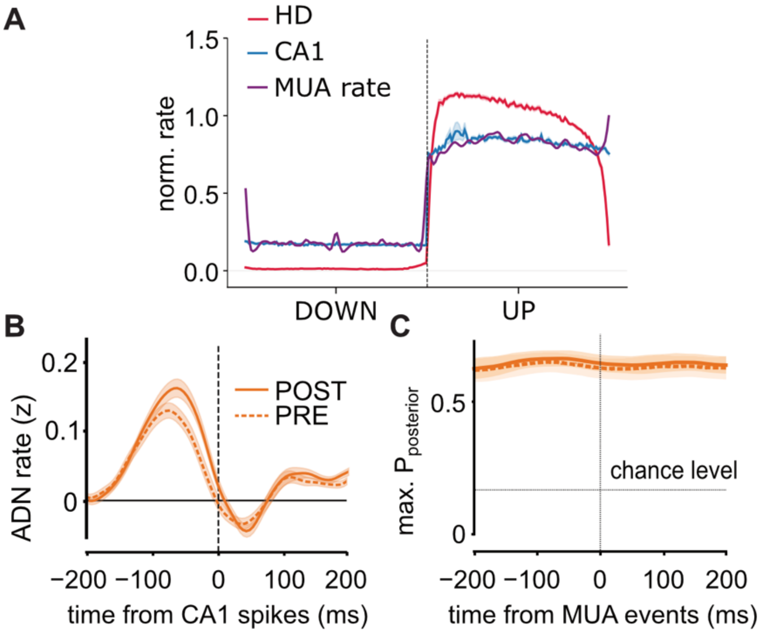


**Supplementary Figure 3 | Co-modulation of ADN and CA1 activity.**

**A**) Modulation of ADN-HD activity, CA1 neuronal activity, and MUA event rate by ADN DOWN and UP phase (each normalized in time)

**B**) ADN-HD cell rate as a function of CA1 spikes (all cells, not restricted to MUA events).

**C**) Average maximum posterior probability of a HD decoder around time of hippocampal MUA events.

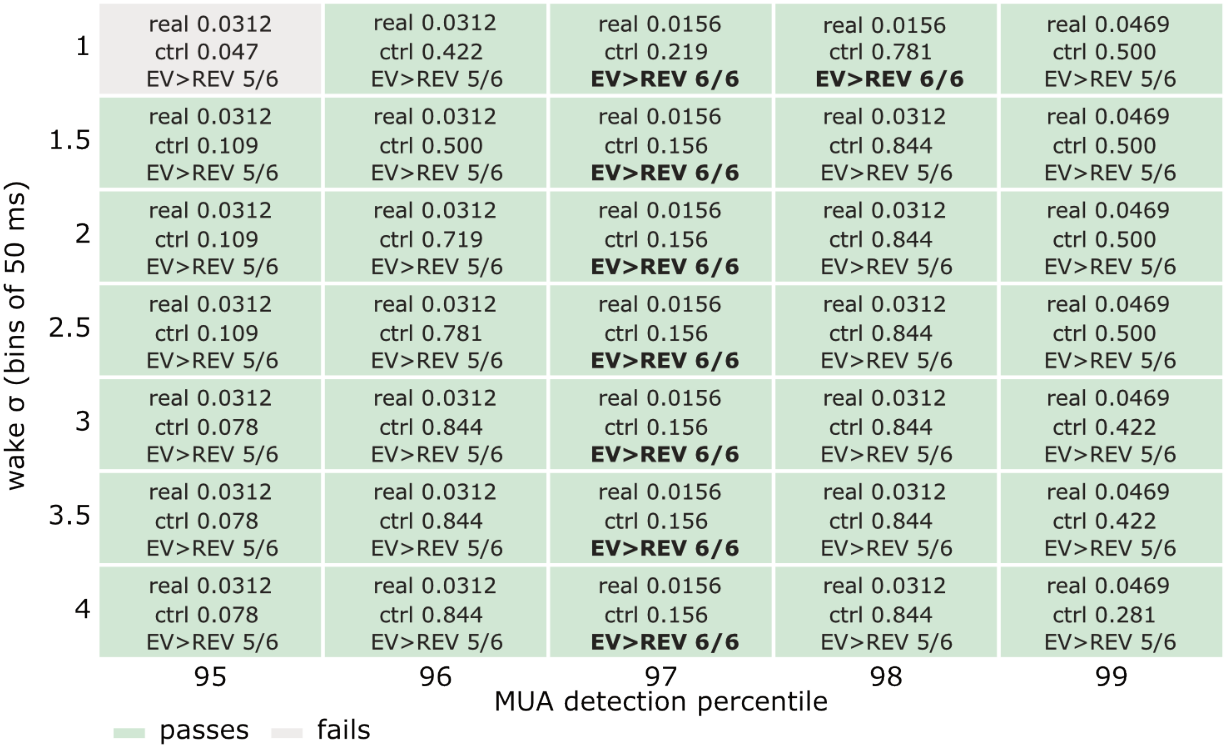

| wake σ (bins of 50 ms) | 95 | 96 | 97 | 98 | 99 |
|---|---|---|---|---|---|
| 1 | real 0.0312<br>ctrl 0.047<br>EV>REV 5/6 | real 0.0312<br>ctrl 0.422<br>EV>REV 5/6 | real 0.0156<br>ctrl 0.219<br>**EV>REV 6/6** | real 0.0156<br>ctrl 0.781<br>**EV>REV 6/6** | real 0.0469<br>ctrl 0.500<br>EV>REV 5/6 |
| 1.5 | real 0.0312<br>ctrl 0.109<br>EV>REV 5/6 | real 0.0312<br>ctrl 0.500<br>EV>REV 5/6 | real 0.0156<br>ctrl 0.156<br>**EV>REV 6/6** | real 0.0312<br>ctrl 0.844<br>EV>REV 5/6 | real 0.0469<br>ctrl 0.500<br>EV>REV 5/6 |
| 2 | real 0.0312<br>ctrl 0.109<br>EV>REV 5/6 | real 0.0312<br>ctrl 0.719<br>EV>REV 5/6 | real 0.0156<br>ctrl 0.156<br>**EV>REV 6/6** | real 0.0312<br>ctrl 0.844<br>EV>REV 5/6 | real 0.0469<br>ctrl 0.500<br>EV>REV 5/6 |
| 2.5 | real 0.0312<br>ctrl 0.109<br>EV>REV 5/6 | real 0.0312<br>ctrl 0.781<br>EV>REV 5/6 | real 0.0156<br>ctrl 0.156<br>**EV>REV 6/6** | real 0.0312<br>ctrl 0.844<br>EV>REV 5/6 | real 0.0469<br>ctrl 0.500<br>EV>REV 5/6 |
| 3 | real 0.0312<br>ctrl 0.078<br>EV>REV 5/6 | real 0.0312<br>ctrl 0.844<br>EV>REV 5/6 | real 0.0156<br>ctrl 0.156<br>**EV>REV 6/6** | real 0.0312<br>ctrl 0.844<br>EV>REV 5/6 | real 0.0469<br>ctrl 0.422<br>EV>REV 5/6 |
| 3.5 | real 0.0312<br>ctrl 0.078<br>EV>REV 5/6 | real 0.0312<br>ctrl 0.844<br>EV>REV 5/6 | real 0.0156<br>ctrl 0.156<br>**EV>REV 6/6** | real 0.0312<br>ctrl 0.844<br>EV>REV 5/6 | real 0.0469<br>ctrl 0.422<br>EV>REV 5/6 |
| 4 | real 0.0312<br>ctrl 0.078<br>EV>REV 5/6 | real 0.0312<br>ctrl 0.844<br>EV>REV 5/6 | real 0.0156<br>ctrl 0.156<br>**EV>REV 6/6** | real 0.0312<br>ctrl 0.844<br>EV>REV 5/6 | real 0.0469<br>ctrl 0.281<br>EV>REV 5/6 |



**Supplementary Figure 4 | Parameter sweeps for ADN-CA1 reactivation during CA1 MUA events of entire NREM sleep sessions.** The two parameters are the percentile of MUA activity to identify MUA events and the width of the smoothing window for wake data. Green grids (“pass”) show set of parameters leading to a significant reactivation on real events and not significant on the controls (matched number of control time bins during NREM sleep).

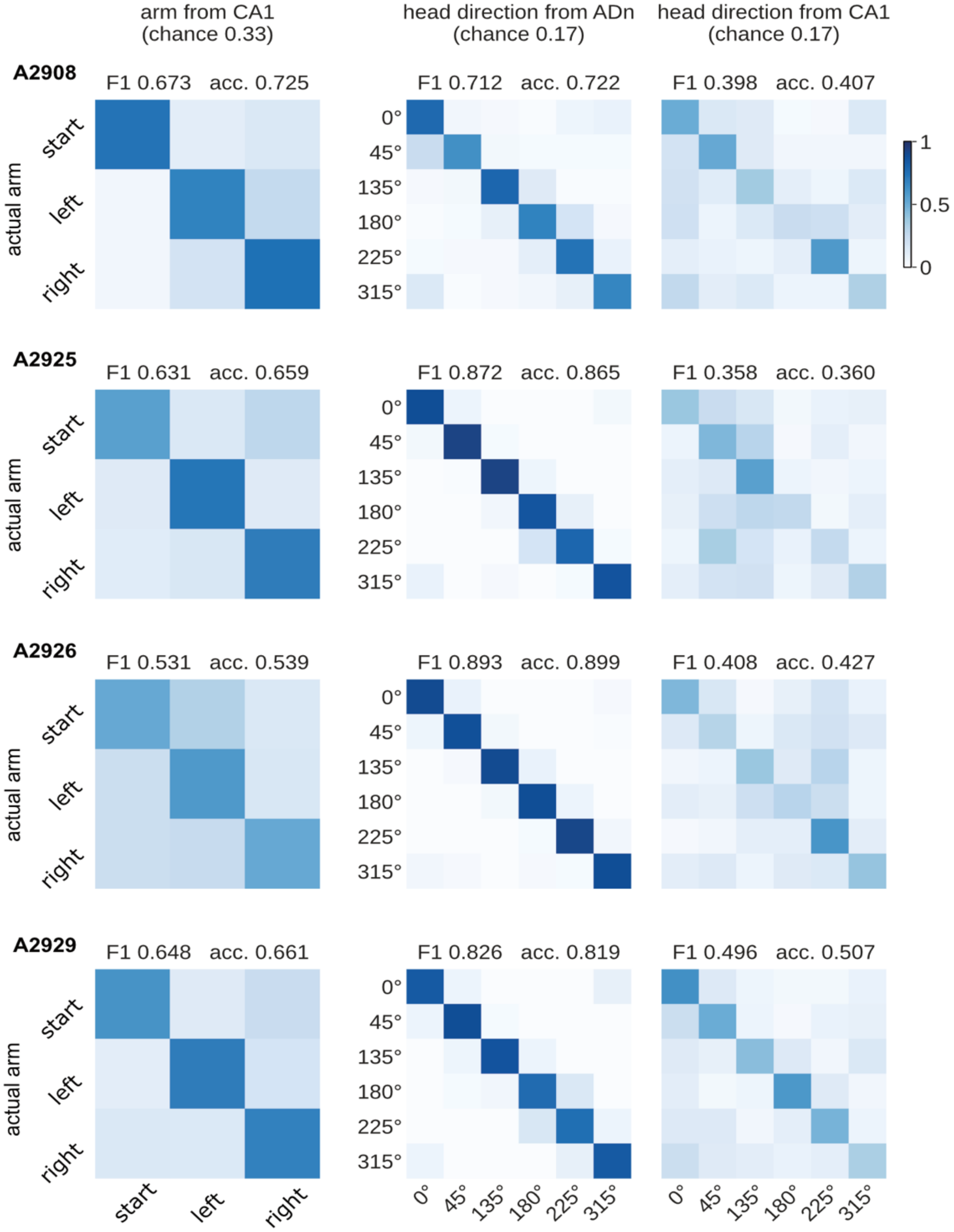


**Supplementary Figure 5 | Arm and head-direction decoding accuracy during wakefulness, by animals.** First column, confusion matrix of true and decoded arms from CA1 activity. Second column, confusion matrix of true and decoded head-direction from ADN activity. Third, same as second, but from CA1 activity.

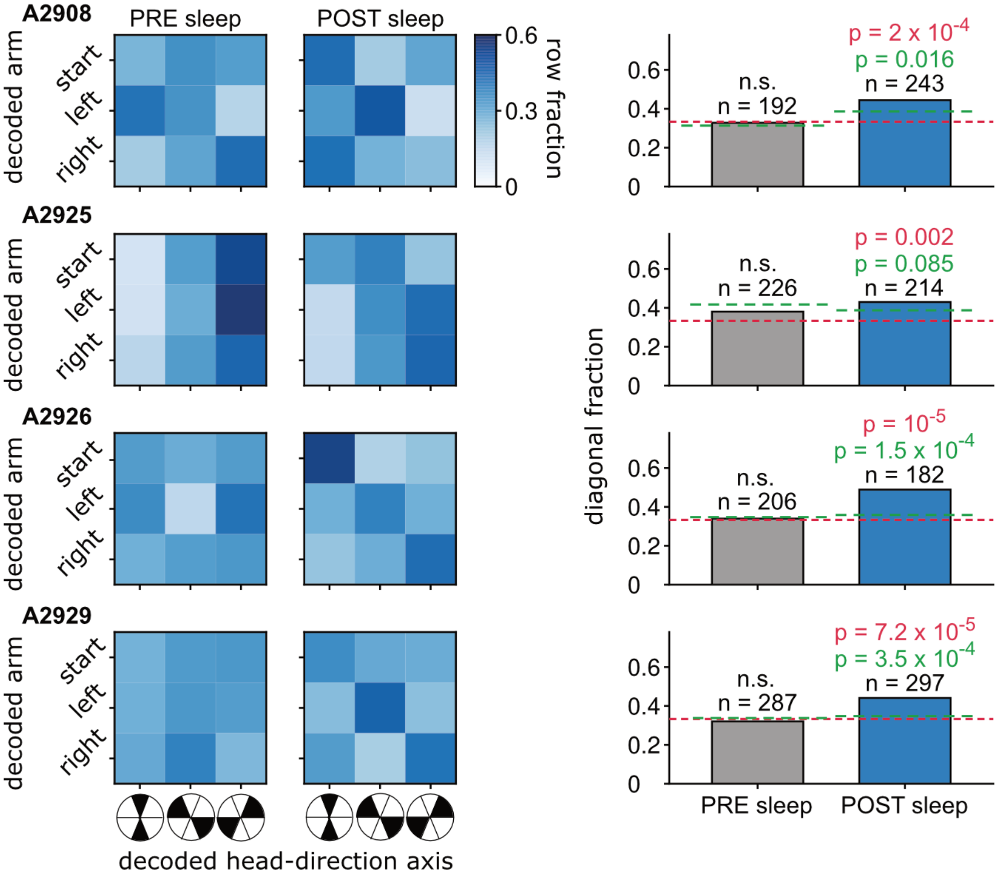


**Supplementary Figure 6 | Agreement of CA1 replay and decoded path axis from ADN, by animals.** Each row shows, left, the confusion matrices of decoded arm and head-direction axis for sleep PRE and POST, and right, the fraction of diagonal (i.e. agreement) events; red dashed line and p values, chance level (1/3) and one-sided binomial test against chance; green dashed lines and p values, per-animal permutation null and permutation test.

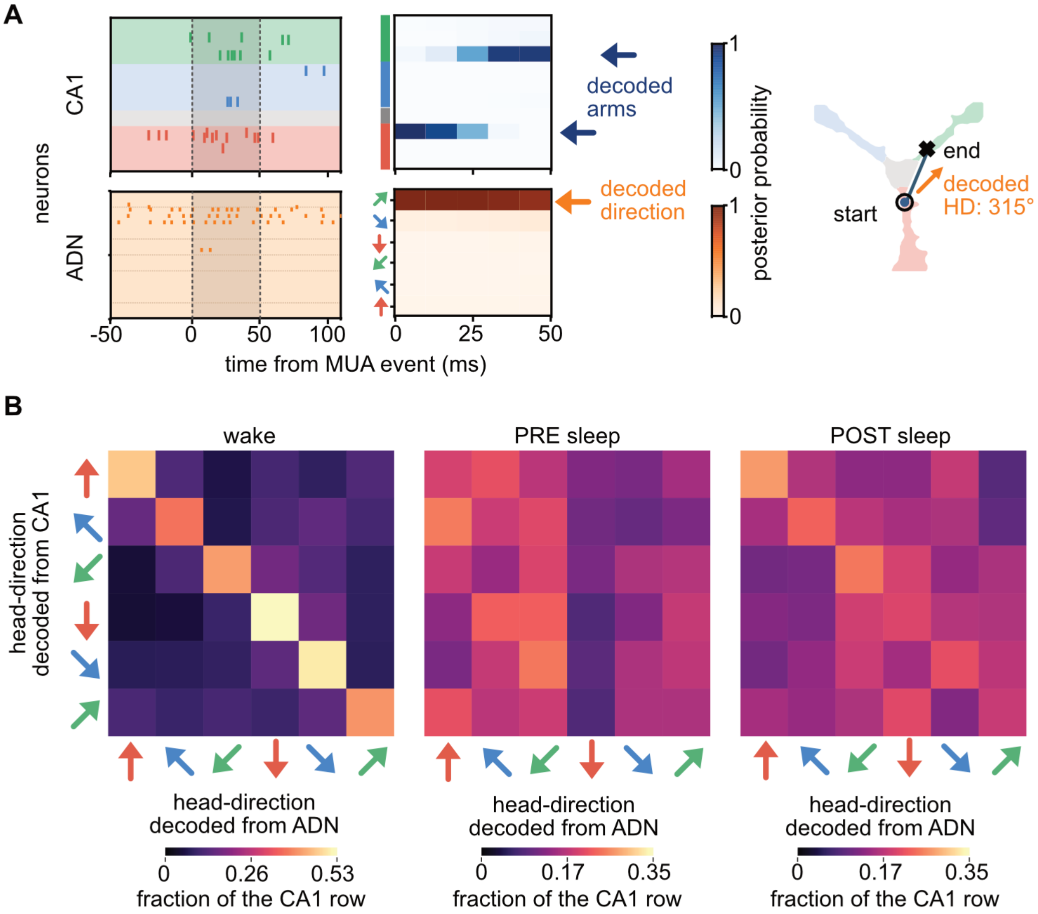


S**upplementary Figure 7 | Alignment of CA1 replay and ADN decoded direction.**

**A**) Example replay episode, from left to right: raster of unit activity in CA1 and ADN, decoded arms (top) and direction (bottom); illustration of the replay episode on the y-maze.

**B**) Confusion matrix for each 6 directions on the Y-maze during wake, PRE sleep and POST sleep. PRE sleep: $p=0.42$; POST Sleep: $p=2x10^{-5}$ (Permutation test)

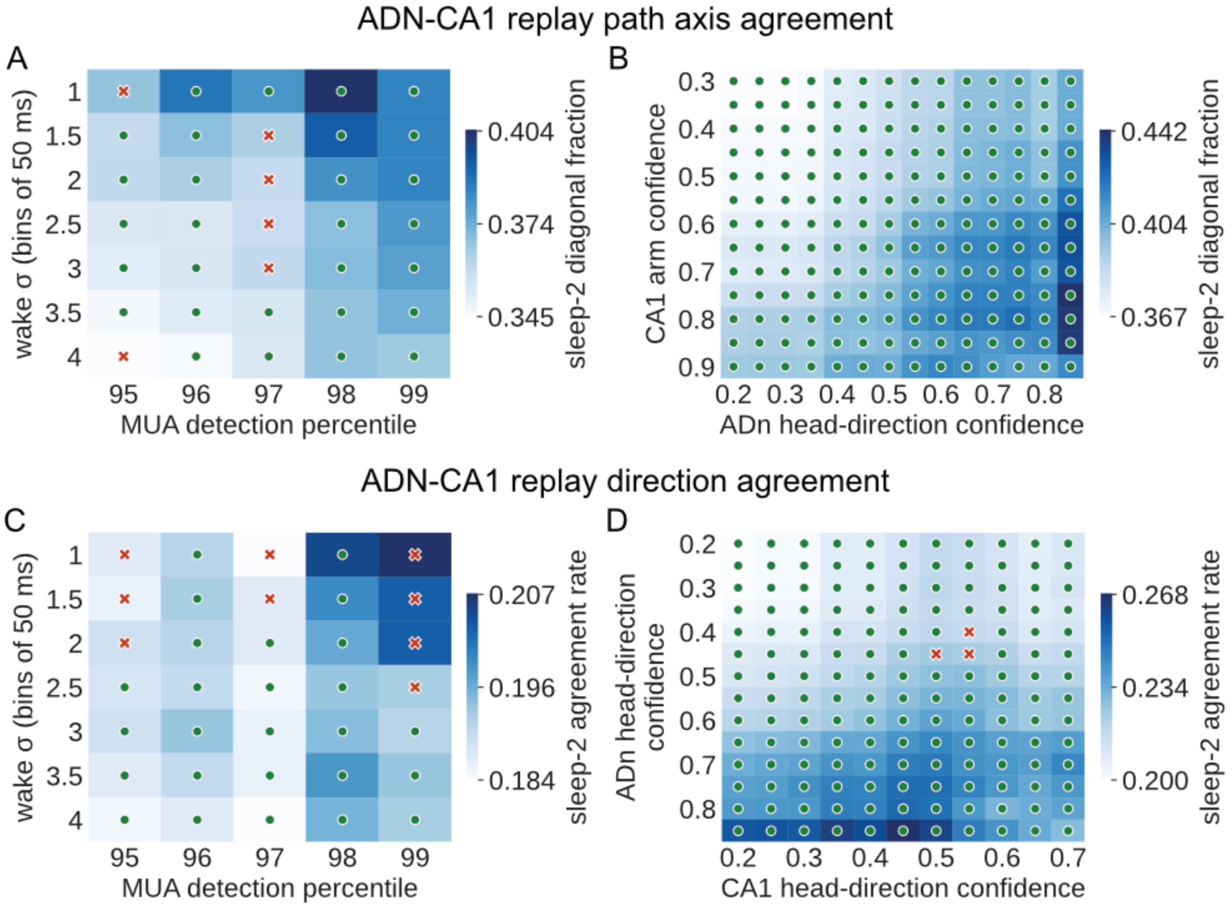


**Supplementary Figure 8 | Parameter sweeps for the replay analysis.**

**A**) Result of the replay of path axis agreement for different wake smoothing window and MUA detection percentile. Green dots indicate significant differences when using the permutation test.

**B**) Strength of replay (diagonal terms of the POST sleep confusion matrix) for different confidence thresholds for ADN-HD and CA1-arm decoding.

**C-D**) Same as A) and B), but for the agreement of replay direction (**Supplementary Fig. 7**).

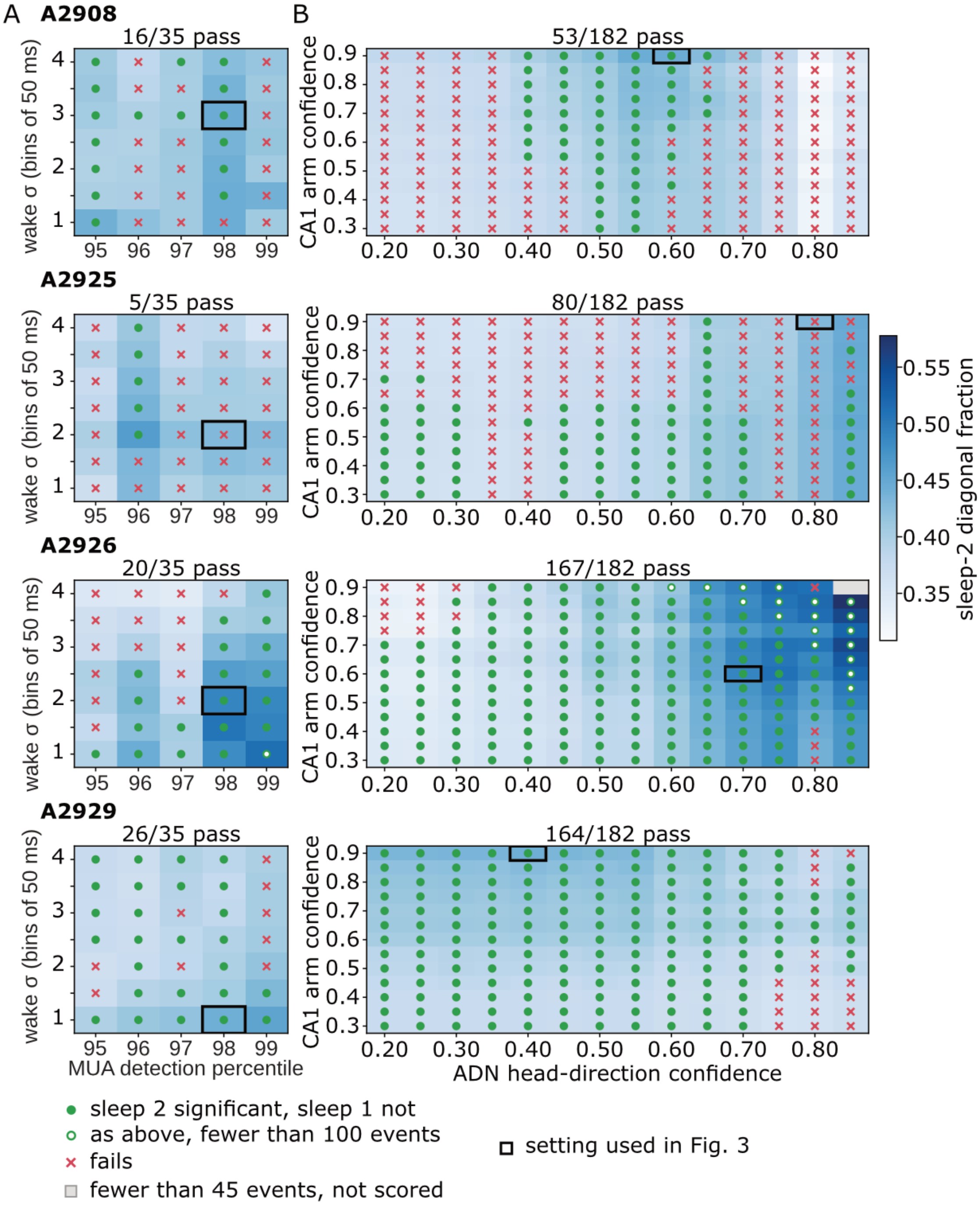


**Supplementary Figure 9 | Parameter sweeps for the replay analysis, within each mouse separately.**

**A**) Agreement between decoded arm and decoded head-direction axis during POST sleep for each mouse, as a function of the wake smoothing window and the MUA detection percentile, with that mouse's confidence thresholds used in Figure 3. Permutation test was used to access significance

**B**) The same, as a function of the CA1 arm and ADN head-direction confidence thresholds, with wake smoothing and MUA detection percentile at that mouse's values. Colour codes for the POST sleep diagonal fraction. A cell passes (filled green circle) when the POST sleep diagonal is significant for that mouse alone and PRE sleep is not (permutation of decoded axis labels across events, 10,000 shuffles, alpha = 0.05); open green circles mark cells resting on fewer than 100 events, and grey cells, resting on fewer than 45 events (15 per arm), are not scored. The black outline marks the setting used in Figure 3.
